# Associations between predicted metabolic pathways of gut microbiota and stunting in rural Malawian young children

**DOI:** 10.64898/2026.12.17.775040

**Authors:** Peter Mangani, David Chaima, Benjamin Kumwenda, Ulla Ashorn, Yue Mei Fan, Jaden Bendabenda, Ken Maleta

## Abstract

Stunting affects 22% of children under the age of five globally. In Malawi, this problem is particularly pronounced, impacting a staggering 37% of children in the same age group. The consequences of stunting are far-reaching, affecting health, cognition, education, and socioeconomic prospects. While previous research has established a link between the gut microbiota and stunting, the precise underlying mechanisms remain elusive. We conducted a retrospective cross-sectional study in rural Malawian young children aged at 30 months using previously generated 16S rRNA sequence data from 536 faecal samples to identify metabolic pathways encoded by the gut bacterial genes that might be differentially abundant in stunted versus non-stunted young children. Using the previously generated FastQ files, we employed the QIIME2 pipeline to generate amplicon sequence variants (ASVs). PICRUSt2 was then used to predict metabolic pathways from the ASVs, and statistical comparisons of relative pathway abundances were performed using R. We identified 377 metabolic pathways, which were further grouped into 10 overarching super pathways using a lasso model. In Wilcoxon rank-sum tests, predicted superpathway of polyamine biosynthesis I had lower abundance in stunted than non-stunted young children after Benjamini-Hochberg adjustment, while creatinine degradation II showed a nominal reduction and was retained for exploratory evaluation due to its potential clinical relevance. These findings suggest an inverse association between stunting and predicted microbial polyamine biosynthesis I, although the direction of this association is unclear, warranting further investigation.

## Introduction

Among the many health challenges faced by populations in low-income settings, childhood stunting stands out as a pervasive concern with lifelong implications. Characterized by impaired linear growth and development [1–4], stunting affects millions of children globally, particularly in regions like sub-Saharan Africa [5], where malnutrition and limited access to healthcare prevail.

To elucidate the biological mechanisms underlying this condition, increasing attention has turned to the human gut microbiota. Advancements in high-throughput sequencing technologies[6] have unveiled the complex interplay between the human gut microbiota and host health[7]. The gut microbiota has been recognized as a critical modulator of various physiological processes, including nutrient metabolism[8], immune system development[9–11], and even cognitive function [12,13].

While the multifaceted causes of stunting involve a combination of socioeconomic, nutritional, and environmental factors, alongside chronic inflammation and subclinical infections[14], recent research has begun to shed light on the potential involvement of the gut microbiota[1,4,15,16].Studies have examined the link between the gut microbiome and inflammation[17], which is a significant factor in stunting. Inflammation can have a direct effect on growth by reducing nutrient absorption[18] among other things damaging the intestinal lining thereby making it difficult for nutrients to pass through the intestinal wall and altering the hormonal environment necessary for normal development [19]. Chronic inflammation can lead to systemic changes that can ultimately impair growth and development, particularly in early life when growth is most rapid[20]. While it is clear from these reports that the gut microbiota plays a role in growth outcomes of children including stunting, it remains unclear whether the gut microbiota utilizes certain metabolic pathways to promote or inhibit growth in children.

This manuscript seeks to contribute to the field of microbiota-host interactions by investigating the associations between metabolic pathways predicted from 16S rRNA sequencing data of gut microbiota and the stunting growth outcomes of rural Malawian young children. By leveraging the wealth of genetic information contained within the microbiome, this study aims to identify potential metabolic pathways that are important in stunting in rural Malawian young children.

## Materials and Methods

### Study design, period, population and sample size

Our research was a retrospective cross-sectional study nested within the International Lipid-based Nutrient Supplements DYAD (iLiNS-DYAD) trial (NCT01239693), which took place in Mangochi, southern Malawi between 2011 to 2015. The details of iLiNS-DYAD trial have been previously described[21–24]. In summary, the iLiNS-DYAD trial was a randomized, single-blinded, parallel group-controlled trial conducted in rural Malawi. Its purpose was to investigate the health effects of supplementing maternal diet during pregnancy and lactation, as well as infant diet from 6 to 18 months of age, using high-energy, micronutrient-fortified small quantity lipid-based nutrient supplements (SQ-LNS). Stool samples from the young children were collected at 6,18 and 30 months for sequencing. The present study utilised FastQ files of 16S rRNA sequence data generated from stool samples of 30 months old children enrolled in the iLiNS-DYAD trial. In total, we analysed 579 FastQ files of 16S rRNA sequence data along with their corresponding metadata.

### Faecal sample collection

The sample collection was as previously described [21–23]. Briefly, mothers received training to collect faecal samples from their participating children at 30 months of age within the comfort of their homes. A day before the scheduled sample collection visit, the mothers were provided with sample collection tubes. Any samples suspected to be from diarrhoea cases were excluded, and the visit was rescheduled for two weeks later. The tubes containing faecal matter were meticulously sealed, labelled, and promptly stored in a Ziploc bag placed on a frozen ice pack within a cooler bag. These samples were then transported to a satellite clinic within 6 hours of sample collection for a brief storage at -20°C before being transported to the central clinic in Mangochi for storage at -80°C. The samples were then later shipped on dry ice to the USA for a 16S rRNA sequencing at Washington University in St. Louis, Missouri.

### Inclusion and exclusion criteria

Children enrolled in the parent cohort with paired anthropometric measurements and a single faecal 16S rRNA sequence file collected at 30 months of age (one FastQ file per participant; n =579) were eligible for inclusion. In the iLiNS-DYAD cohort, the household assets Z-score is a standardised measure of household wealth (mean = 0, SD =1) derived using principal components analysis of household assets and housing characteristics[25,26]. Two exclusion criteria were defined a priori to downstream analysis. First, 43 FastQ files (7.4%) with household assets Z-score greater than 0.4 were excluded to balance socioeconomic status across comparison groups and compare stunted and non-stunted children within a similar wealth range, leaving 536 FastQ files (stunted: n = 268; non-stunted: n = 268). Although no published standard defines a >0.4 cut off, this threshold was applied during sample selection while acknowledging potential selection bias toward lower asset households. Second, 8 FastQ files (1.4%) were excluded during sequence quality filtering based on read quality (Phred score below 20), leaving 528 FastQ files (91.2%) for downstream analysis as shown in **Fig 1**.

**Fig 1:**
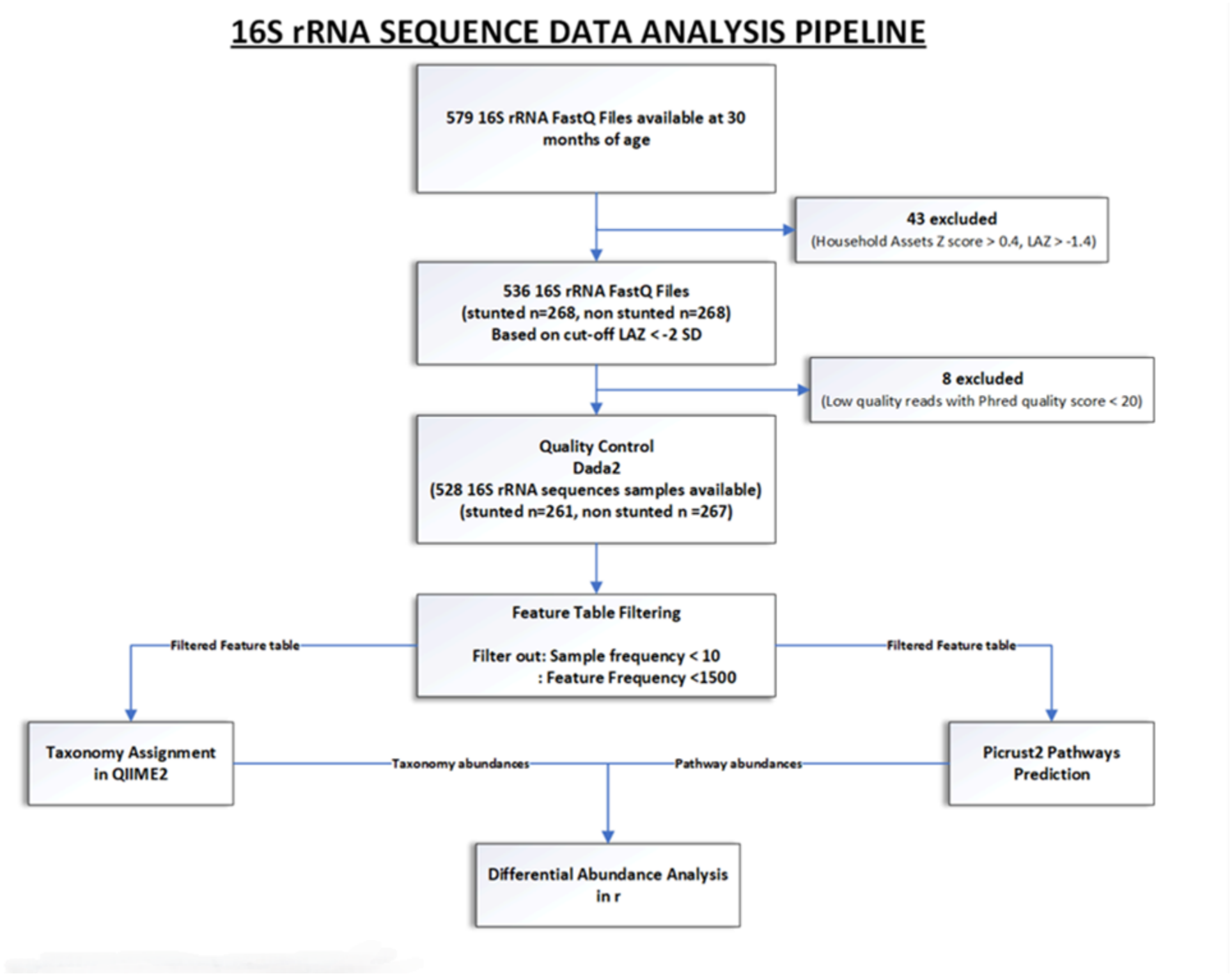
16S rRNA sequence data processing pipeline. The analysis started off with 579 16S rRNA fastQ files. After quality filtration using q2-dada2 plugin in QIIME2, 528 16S rRNA fastQ files remained (stunted: n= 261, non-stunted: n=267) for further microbial and functional profile analysis

### 16S rRNA gene sequencing and sequence processing

Total genomic DNA was isolated from stool samples obtained from 579 young children at 30 months of age, and 16S rRNA gene amplicon sequencing was performed on the isolated DNA as detailed elsewhere[21,22]. Initially, stool samples were homogenized by grinding them in the presence of liquid nitrogen. Subsequently, DNA libraries were prepared by amplifying the V4 region (∼250 bp) of the 16S rRNA gene. These DNA libraries were then sequenced using the Illumina MiSeq platform[27,28] for a total of 600 cycles, resulting in 579 FastQ files at 30 months of age prior to the eligibility and quality exclusions detailed in the inclusion and exclusion criteria subsection.

We then imported the 536 FastQ files along with the associated metadata into QIIME2[29] for processing. Sequence quality control and denoising were carried out using the q2-dada2 plugin within QIIME2 version 2023.21. During denoising, 8 FastQ files were excluded because read quality fell below a Phred score of 20, leaving 528 FastQ flies (stunted: n = 261, non-stunted: n = 267). The q2-dada2 plugin inferred exact amplicon sequences variants (ASVs) from the denoised reads, and taxonomy was assigned to the ASVs using a naïve Bayes classifier[30] pretrained on greengenes 16S database [31,32] to generate an ASV table. To remove spurious ASVs, we retained only bacterial ASVs identified to the genus level with a sample sequences frequency greater than 10 of the total number of sequences and feature frequency greater than 1500 in any sample, as shown in **Error! Reference source not found.**.

### Statistical analysis

In order to ascertain intragroup variability, the Shannon (H) and Simpson (D) diversity indices were computed from the ASVs using the phyloseq package (v1.19) [33]. The Shannon diversity index captures both species richness and evenness within a sample, while the Simpson diversity index focuses on the proportional abundance of dominant species. Higher scores in both Shannon and Simpson indices indicate greater diversity. To assess differences in Shannon and Simpson distributions between stunted and non-stunted reference group, statistical tests were applied: ANOVA for Shannon and non-parametric Kruskal-Wallis for Simpson, with raw p values adjusted for multiple testing using the Benjamini-Hochberg False Discovery Rate (FDR).

Additionally, weighted and unweighted Unifrac distance matrices were calculated to measure bacterial phylogenetic distances among samples between stunted and non-stunted groups. PERMANOVA with 999 permutations was employed to compare bacterial community compositions between stunted and non-stunted groups using both weighted and unweighted UniFrac distances. The resulting differences in UniFrac clustering were visualized through principal coordinate analysis (PCoA) plots.

A Random Forest classification model was employed to identify bacterial taxa associated with stunted growth in young children. Following quality control and filtering, 528 usable samples were divided into training (80%) and cross-validation (20%) sets. The Random Forest model was trained using 5-fold cross validation on the training data, and its predictive performance was subsequently evaluated using the validation dataset. A confusion matrix and ROC curve analyses were employed to assess the model’s ability to distinguish between bacterial communities in stunted (LAZ < -2) and non-stunted (reference group; LAZ >= -2) young children. Feature importance metrics were extracted to rank discriminatory taxa, while univariate Wilcoxon rank sum test was conducted to evaluate group differences in relative abundance, applying the Benjamini-Hochberg procedure to control for false discovery. In order to estimate the magnitude and direction of association (odds ratios and 95% confidence intervals) relative to the non-stunted reference group and while accounting for data sparsity and potential separation in low abundance taxa, univariate Firth’s penalised likelihood logistic regression was fitted on Z-score standardised relative to abundances.

Metagenomic functional profiles were predicted from the 16S rRNA sequence data using PICRUSt2 [34] and a reference genome database. We included in the PICRUSt2 analysis ASV abundance data from 528 16S rRNA sequences samples that passed previously described quality control measures as shown in **Fig 1**. Briefly, unique sequences representing the previously defined ASVs were added to the reference multiple-sequence alignments and phylogeny containing 4377 genes of archaea and bacteria from the Integrated Microbial Genome Database [33]. Hidden state prediction based on position of ASV sequences in the reference phylogeny was used to predict gene family abundances. To estimate functional profiles of each sample, gene family abundances per ASV were adjusted for ASV abundance value per sample. Sample functional profiles were finally utilized to infer MetaCyc pathway [35] abundances. To identify the most critical pathways for predicting stunting, a lasso regression [36] model was applied using the glmnet package (v5.2). This model selectively reduces the coefficients of uninformative variables to zero, and the tuning parameter (lambda) was determined through ten-fold cross-validation with a fixed random seed set to 1000 to ensure reproducibility. Subsequently, a Wilcoxon ranked sum test was conducted on pathways returned by the lasso model to evaluate whether there were significant differences in their abundance between stunted and non-stunted groups. To quantify the clinical risk associated with these candidate pathways and estimate odds ratios (OR) with 95% confidence intervals (CI), pathway abundances were Z-score standardized (mean = 0, standard deviation = 1) and evaluated using univariable binomial logistic regression models with binary stunting status as the outcome. To control for false positives, arising from multiple hypothesis testing, p-values across all functional pathway comparisons were adjusted using the Benjamin-Hochberg FDR procedure. The cut-off for statistical significance was set at BH adjusted p ˂ 0.05, while nominally significant features at unadjusted p < 0.05 were retained for exploratory evaluation.

Covariate selection was based on available metadata, collinearity with the stunting outcome, and model parsimony. Because stunting was defined from LAZ, LAZ was retained as the primary anthropometric measure of interest and related anthropometric variables were excluded to avoid collinearity. Broader cohort and trial variables reported in parent trial publications, such as gestational age, caesarean delivery, maternal education, and drinking water source among others, were not available in the modeling metadata, and other available variables such as age, length, weight-for-age Z score (WAZ) and weight-for-length Z score (WLZ), were excluded to maintain model parsimony. Binomial logistic regression models were fitted with pathway abundance and their interaction term. Data processing, statistical modelling and visualizations were executed in R (v4.5.2) within the RStudio IDE (v2026.10.1) using the tidyverse (v2.0.0) suite, reshape2, and ggplot2 (v4.0.3)

### Ethical considerations

The parent iLiNS-DYAD trial adhered to Good Clinical Practice guidelines and the ethical standards outlined in the Helsinki Declaration and was approved by the University of Malawi College of Medicine Research and Ethics Committee (COMREC) under protocol number P.08/10/972. Legal guardians/parents of the children consented for the metadata and samples to be used for other studies. The trial details were recorded at the clinical trial registry at the National Institutes of Health (USA) (www.clinicaltrials.gov), under registration number NCT01239693.

For this secondary analysis, permission to use the 16S rRNA sequence data and associated metadata was granted by the iLiNS-DYAD project leadership on 10 October 2022, subject to ethical review. Formal ethical clearance for the study was subsequently granted by COMREC (now Kamuzu University of Health Sciences Research Ethics Committee, KUREC) on 5 June 2023 under protocol number P.04/23/4062. Following ethical clearance, the dataset was accessed for research purposes on 5 June 2023. All records were de-identified prior to access, and the authors had no access to information that could identify individual participants during or after data analysis.

## Data and code availability

The V4 16S rRNA sequence data analysed in this study are publicly available in the European Nucleotide Archive (ENA) database under accession number PRJEB29433. All taxonomic analysis, functional pathway prediction scripts, lasso feature selection routines, and generalised linear modelling code used in this study are publicly available on GitHub at https://github.com/peterm-space/metagenomics-analysis-with-r. Because the accompanying child anthropometric and participant metadata from iLiNS-DYAD Malawi cohort contain sensitive human participant information governed by ethics restrictions, they cannot be shared publicly ; qualified researchers may apply for the access to the de-identified metadata through the Kamuzu University of Health Sciences Research Ethics Committee(KUREC, formerly COMREC), in coordination with the iLiNS-DYAD Malawi study data governance committee.

## Results

### Baseline characteristics of study participants

In total, 579 16S rRNA sequence files were available from stool samples of rural Malawian children at 30 months of age. Among the included children, length-for-age Z score (LAZ) at birth was -1.0, gestational age was 39.7 weeks (interquartile range: 38.7 to 40.6), 6% were born through caesarean section, and a mean LAZ at 30 months was -2.5 with approximately 86% relying on borehole, well, river, or lake water for drinking. A total of 43 samples were excluded based on the household assets Z-score criterion; those excluded came from households with a higher mean asset score and had a mean LAZ score at or above -1.4 at the 30 months of age as shown in **Table 1**. This left 536 samples at 30 months of which 268 were classified as non-stunted and 268 as stunted as shown in **Error! Reference source not found.**, using the World Health Organisation threshold of LAZ greater than two standard deviations below the child growth standard median [37].

**Table 1.** Characteristics of Included and Excluded Study Participants.

| **Characteristic** | **Included** | **Excluded** | **P-value** |
|---|---|---|---|
| Participants, n | 536 | 43 |  |
| Maternal age at enrolment, years: Median (IQR) | 25 (20;29) | 23 (19;28) | 0.009 |
| Maternal height, cm: Mean (SD) | 156.1(5.7) | 156.0(5.6) | 0.68 |
| Maternal education completed, years: Median (IQR) | 3 (0;6) | 4 (2;8) | 0.006 |
| Gestational age at birth, weeks: Median (IQR) | 39.7 (38.7;40.6) | 39.3 (37;40) | 0.0003 |
| Child born by caesarean section: Proportion (%) | 6% | 5% | 0.62 |
| LAZ at 30 months: Mean (SD) | -2.55 (2.7) | -1.4 (1.2) | <0.001 |
| LAZ at birth: Mean (SD) | -1.0(1.1) | -1.6(1.3) | <0.001 |
| Household assets Z-score: Mean (SD) | -0.1 (0.9) | 0.4 (1.2) | <0.001 |
| Source of drinking water is borehole, well, river or lake | 86% | 69% | <0.001 |

Characteristics of included and excluded participants. Values are in mean (standard deviation) or percentage. p-values are obtained from t-test (continuous variables). LAZ (Length-for-age Z-score).

### Stunted growth in young children at 30 months not associated with major shifts in gut microbiota diversity

Five hundred and twenty-eight (528) samples remained after quality control and filtration process in QIIME2 and accounted for 4,377 features and 9,649,880 reads. Shannon and Simpson indices for both stunted and non-stunted groups exhibited a similar range of alpha diversity (p value 0.65 and 0.79 respectively), but with different median values as shown in **Fig 2**, implying an overlap between the two groups and suggesting that some stunted individuals may have similar diversity levels to non-stunted individuals. Further, the spread of data points within each group indicated variability, emphasising that not all individuals within a class have identical diversity levels. Unweighted Unifrac (R^2^ = 0.002, F=1.01, p=0.363) and weighted UniFrac (R^2^ <0.001, F=0.523, p= 0.66) distances between stunted and non-stunted groups revealed datapoints clustered within the centre of the PCoA plot **Fig 3**, indicating a high degree of overlap in the microbial communities for both categories. Few outliers visible outside the central concentration for the two categories could represent individuals with significantly different gut microbiota compositions.

**Fig 2:**
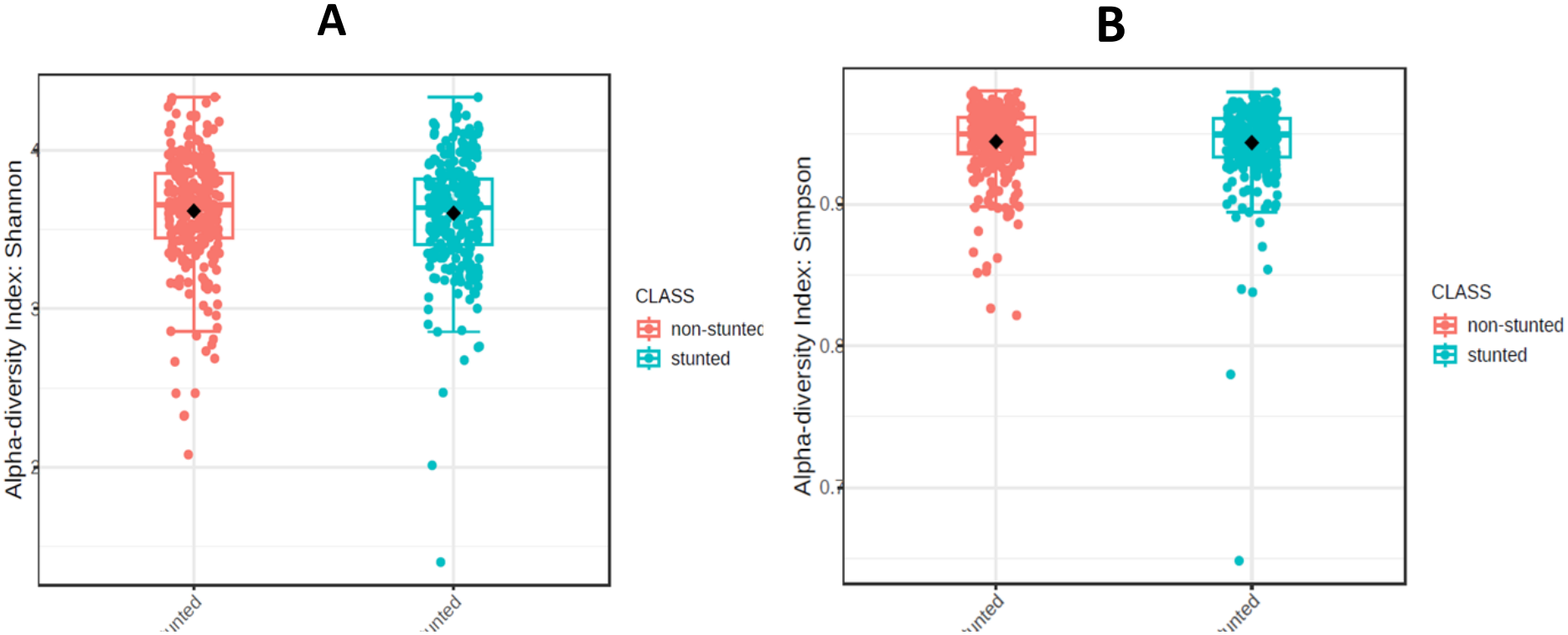
Alpha-diversity using Shannon index (A), (p value: 0.65) and Simpson index(B), (p value:0.79) at specie level represented as boxplot. Each boxplot represents the diversity distribution of a group present with categorical class.

**Fig 3:**
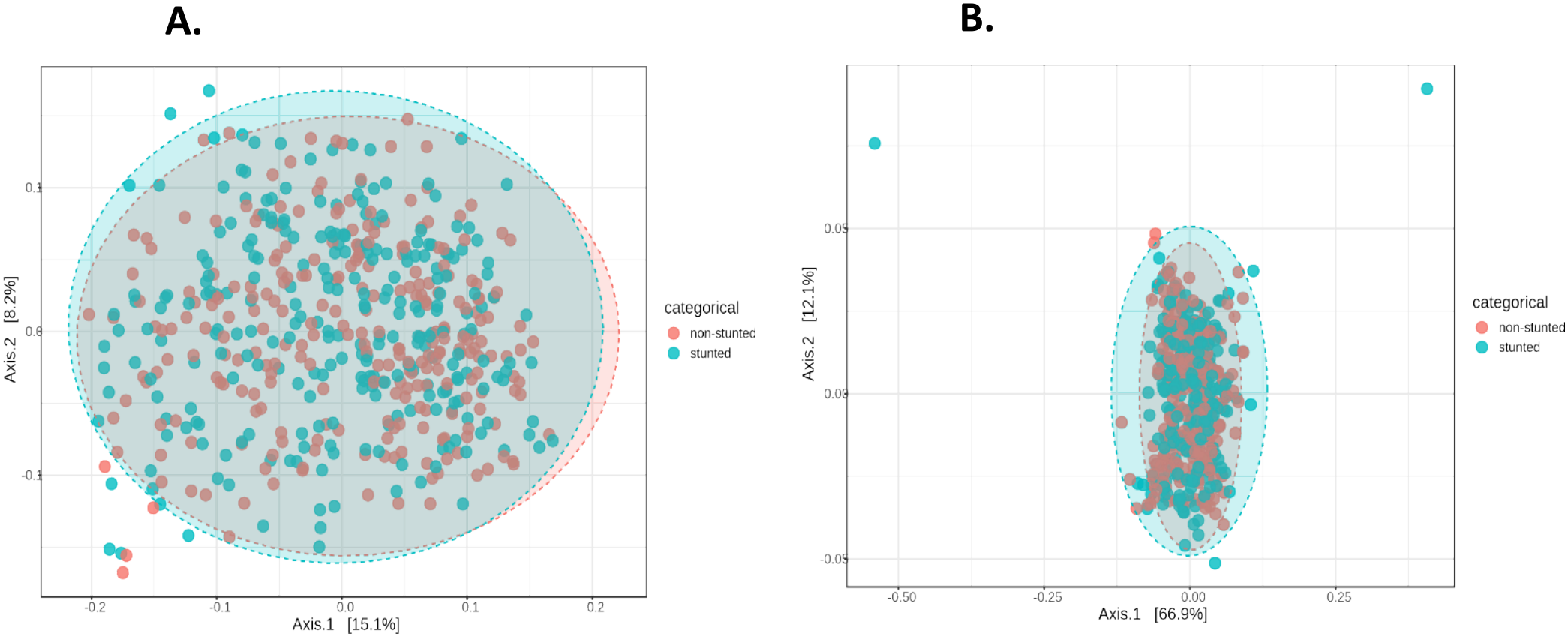
Overall microbiota composition differences by LAZ score. (A) PCoA plot of unweighted UniFrac distances (R2=0.002, F=1.01, p=0.363), (B) PCoA plot of weighted UniFrac distances (R2<0.001, F=0.523, p=0.66). Both non-stunted and stunted data points are clustered around centre of the PCoA, indicating a high degree of overlap in the microbial communities of both categories.

### Random forest model achieved a balanced accuracy of 60% and AUC of 61% in identifying stunted young children at 30 months of age

The RF model demonstrated a balanced accuracy of 60%, with the confusion matrix showing 22 samples accurately classified as non-stunted and 41 samples correctly identified as true instances of stunting as shown in **S1 Table**. Instances of misclassification included 31 test samples erroneously labeled as non-stunted and 11 test samples inaccurately categorized as stunted. Evaluation of model classification performance yielded an AUC of 0.609 or 61% as depicted in **S1 Fig**.

### *Ructibacterium* and *Succinatimonas* showed FDR-adjusted differential abundance in stunted children by Wilcoxon test, but no association with stunting in Firth logistic regression at 30 months of age

An analysis of feature importance score of the random forest model identified key bacterial taxa contributing to stunting classification. An unadjusted Wilcoxon rank sum test between non-stunted (reference group) and stunted groups yielded 48 taxa with differential abundance at p <0.05 as shown in **S2 Table**. Following false discovery rate adjustment of the Wilcoxon p values, only *Ructibacterium* (W= 40,089.0, p <0.001, adjusted p value = 0.044), and *Succinatimonas* (W = 38,576.5, p <0.001, adjusted p value = 0.049) remained statistically significant. However, neither taxon was significantly associated with stunting in Firth’s penalized likelihood logistic regression relative to the non-stunted reference group (*Ructibacterium:* OR = 1.08, 95% CI: 0.91-1.27, p value <0.380, BH adjusted p value = 0.842; *Succinatimonas*: OR = 1.02, 95% CI: 0.89 – 1.17, p value < 0.782, BH adjusted p value =0.946) as shown in **Table 2**.

**Table 2.** Differential abundance (Wilcoxon rank-sum test) and Firth’s penalised likelihood logistic regression results for bacterial taxa comparing stunted and non-stunted children at 30 months of age (n=528: reference group: non-stunted, LAZ >= -2)

| **Taxon (Genus)** | **Wilcoxon W** | **Unadjusted p Value** | **Adjusted p Value** | **Firth OR** | **95% CI** | **Firth P value** | **BH Adjusted Firth p Value** |
|---|---|---|---|---|---|---|---|
| *Ructibacterium* | 40,089.0 | **< 0.001** | **0.044** | 1.08 | (0.91,1.27) | < 0.380 | 0.842 |
| *Succinatimonas* | 38,576.5 | **< 0.001** | **0.049** | 1.02 | (0.89,1.17) | < 0.782 | 0.946 |

Abbreviation: CI, confidence interval, LAZ, length -for -age z -score; OR odds ratio
<sup>a</sup>Benjamin-Hochberg false discovery rate (FDR) adjusted p -value across all tested genera; bold values indicate statistical significance (P value <= 0.05)
<sup>b</sup>Odds ratios and 95% confidence intervals were estimated using univariate Firth’s penalised likelihood logistic regression for the stunted group (LAZ < -2), scaled per 1 – SD increase in Z- Scored standardised relative abundance

### The superpathway of polyamine biosynthesis I showed lower abundance in stunted young children at 30 months of age, with creatinine degradation II retained as an exploratory finding

Predictive metagenomic profiling through PICRUSt2 identified 377 distinct functional metabolic pathways across the faecal samples. Feature selection using lasso regression retained 10 candidate pathways with non-zero coefficients associated with childhood stunting status as shown in **Fig 4**. In unadjusted Wilcoxon rank-sum tests across these 10 lasso selected pathways, three showed lower abundance in stunted children than in non-stunted children at p-value less than 0.05: the superpathway of polyamine biosynthesis I (p value = 0.00363), creatinine degradation II (p value = 0.0183), and Methylphosphonate degradation I (p value = 0.047). After BH FDR adjustment, across the 10 pathways (BH-adjusted p value < 0.05), only the superpathway of polyamine biosynthesis I remained significantly depleted in stunted children (Wilcoxon rank-sum W = 39,942, p value = 0.00036, BH adjusted p value = 0.0363). In univariable binomial logistic regression, higher abundance of the superpathway of polyamine biosynthesis I was nominally associated with lower odds of stunting (OR =0.78 per SD, 95% CI: 0.66-0.93, p value =0.0059) and remained borderline significant after FDR correction (adjusted p value = 0.0530). Creatinine degradation II which was retained as an exploratory pathway based on its unadjusted depletion (Wilcoxon rank-sum W = 38,063, p value = 0.0183, adjusted p = 0.0917), likewise showed nominally lower stunting odds in univariable logistic regression (OR = 0.78 per SD, 95% CI: 0.64 – 0.94). p value = 0.0106, BH adjusted p value = 0.0530). The remaining 7 lasso selected pathways showed no significant differences between groups as shown in **Table 3**.

**Fig 4:**
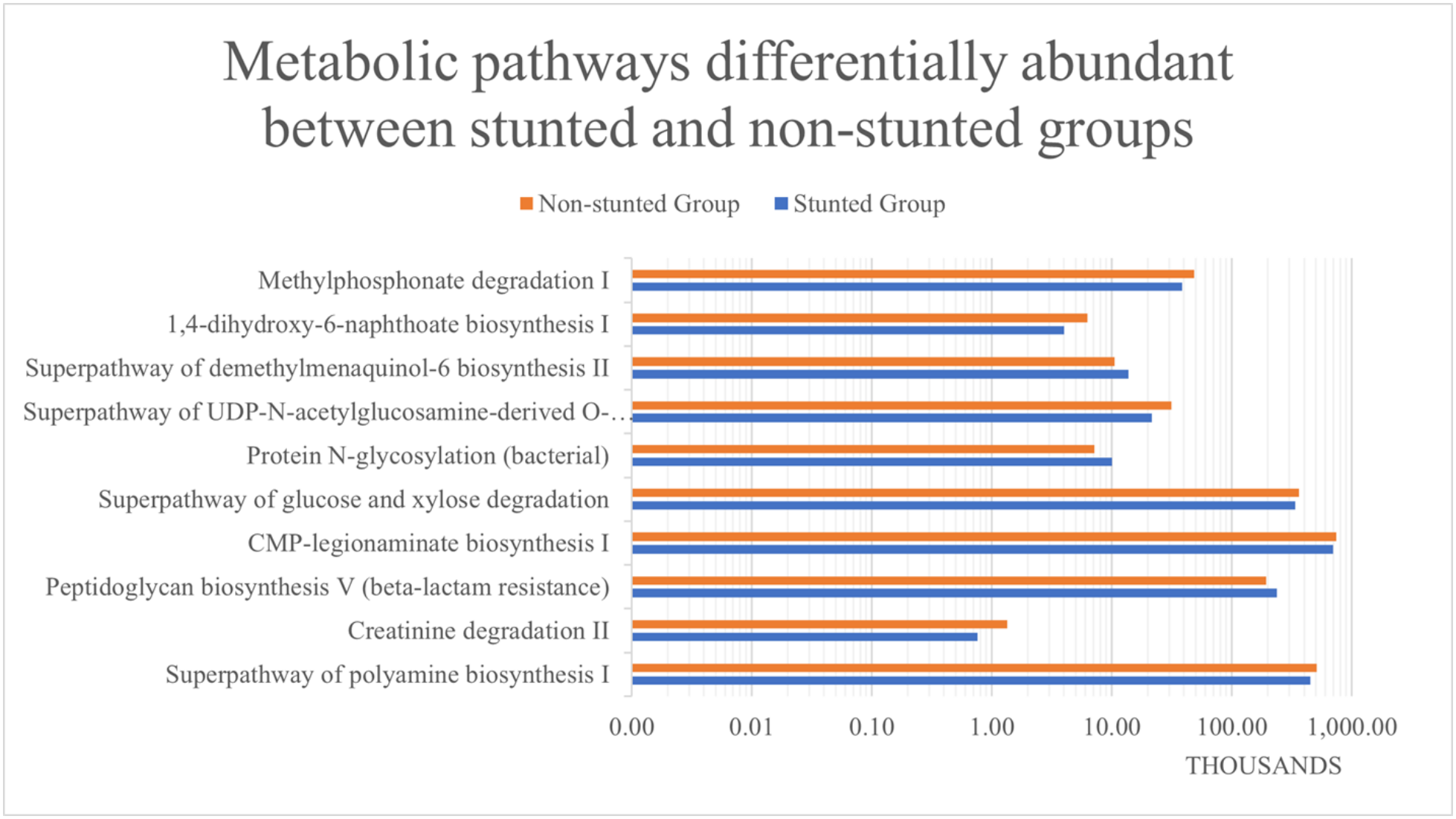
A plot of differentially abundant pathways between stunted and non-stunted young children at 30 months old against their raw abundances given in thousands. On average, most of the metabolic pathways were observed to have reduced abundances in the stunted groups except for the Peptidoglycan Biosynthesis V (Beta-Lactam Resistance) whose abundance was higher in the stunted groups

**Table 3.** Wilcoxon rank-sum and univariable logistic regression results for lasso selected metabolic pathways in stunted and non-stunted children at 30 months of age (n=528).

| **Metabolic Pathway** | **Wilcoxon W** | **Wilcoxon p** | **Wilcoxon Adjusted p** | **OR (per SD)** | **95% CI** | **Logistic P** | **Logistic Adjusted p** |
|---|---|---|---|---|---|---|---|
| Superpathway of polyamine biosynthesis I * | 39,942 | **0.0036** | **0.0363** | 0.78 | 0.66-0.93 | **0.0059** | 0.0530 |
| Creatinine degradation II * | 38,063 | **0.0183** | 0.0917 | 0.78 | 0.64-0.94 | **0.0106** | 0.0530 |
| Peptidoglycan biosynthesis V (beta-lactam resistance) | 31785 | 0.0810 | 0.1863 | 1.21 | 1.02-1.45 | **0.0300** | 0.0600 |
| CMP-legionaminate biosynthesis I | 36936 | 0.2326 | 0.3877 | 0.91 | 0.77-1.08 | 0.2796 | 0.3107 |
| Superpathway of glucose and xylose degradation | 36,107 | 0.4712 | 0.4712 | 0.94 | 0.79-1.11 | 0.4711 | 0.4711 |
| Protein N-glycosylation (bacterial) | 33,402 | 0.4024 | 0.4472 | 1.22 | 1.01-1.49 | **0.0426** | 0.0710 |
| Superpathway of UDP-N-acetylglucosamine-derived O-antigen building blocks biosynthesis | 36,470 | 0.3462 | 0.4328 | 0.84 | 0.70-1.01 | 0.0691 | 0.0988 |
| Superpathway of demethylmenaquinol-6 biosynthesis II | 33006 | 0.28944 | 0.4135 | 1.23 | 1.02-1.49 | **0.0281** | 0.0600 |
| 1,4-dihydroxy-6-naphthoate biosynthesis I | 37,512 | 0.09317 | 0.1863 | 0.8 | 0.66-0.97 | **0.0249** | 0.0600 |
| Methylphosphonate degradation I | 38,332 | **0.04658** | 0.1553 | 0.87 | 0.72-1.05 | 0.1522 | 0.1902 |

*Abbreviations: CI, confidence interval; FDR, false discovery rate; SD, standard deviation. Wilcoxon rank-sum W statistics reflect rank sums for the non-stunted reference group against a theoretical null midpoint of 34,843.5 (n = 267 non-stunted vs. n = 261 stunted). Odds ratios (OR) and 95% CIs were estimated via univariable binomial logistic regression on Z-score standardized pathway abundances (mean = 0, SD = 1) predicting binary stunting status (LAZ < -2). Adjusted P-values reflect Benjamini-Hochberg FDR correction across the ten candidate pathways. Boldface indicates nominal significance (P < 0.05) or FDR-adjusted significance (Adjusted P ≤ 0.05).*

## Discussion

We hypothesized that metabolic pathways predicted from 16S rRNA sequence data are associated with stunted growth outcomes. Using previously collected 16S rRNA sequence data, PICRUSt2 analysis predicted 377 metabolic pathways, of which 10 were identified by a lasso regression model as important for stunting. Among the 10 evaluated metabolic pathways, the superpathway of polyamine biosynthesis I remained statistically significant after Benjamini-Hochberg adjustment in the Wilcoxon rank-sum test. Creatinine degradation II did not remain statistically significant after multiple adjustment testing retained only as an exploratory signal for future investigation given its potential clinical relevance.

In terms of alpha diversity, both the Shannon and Simpsons indices for stunted and non-stunted groups exhibited similar ranges, with an overlap between the stunted and non-stunted groups suggesting diversity similarity between the groups. However, individual variability was noted, implying that not all individuals within a group have identical diversity levels. Regarding beta diversity, low variability was observed on PCoA plots when unweighted and weighted UniFrac distances were computed. Nevertheless, a few outliers were observed, suggesting that some individuals had significantly different gut microbiota compositions.

We further found that in Wilcoxon rank-sum tests, the genera *Ructibacterium* and *Succinatimonas* were the only taxa with significantly higher abundance in the stunted group after Benjamini-Hochberg adjustment, although neither was significantly associated with stunting in Firth’s penalised likelihood logistic regression relative to the non-stunted reference group. Unlike some previous reports [38], we did not observe enrichment of *Acidaminococcus* in the stunted group. Both genera can ferment carbohydrates to produce succinate and acetate. Succinate is a critical metabolite involved in energy production and maintaining metabolic balance [39]. Abnormal changes in succinate concentrations have been linked to several pathological states, including inflammatory bowel diseases (IBD)[14,40,41]. These genera may therefore influence mucosal or systemic inflammatory pathways relevant to linear growth, although their direct role in stunting requires further study.

The lower abundances of the superpathway of polyamine biosynthesis I in the stunted group with an odds ratio of 0.78, suggests that this pathway is 22% less likely to be abundant in stunted young children compared to non-stunted. This reduction may indicate a potential inhibition of cellular growth, leading to stunting phenotypes in young children. The Superpathway of polyamine biosynthesis I is a complex series of biochemical reactions that result in the synthesis of polyamines[42], which are essential organic compounds involved in various cellular processes, including cell growth, proliferation, and differentiation [42–44]. Previous studies suggests that the shortage of polyamines impacts the cell’s ability to make proteins and RNA[45], and this is connected to a decrease in the cell’s overall growth rate. This may possibly explain the lower levels of the superpathway of polyamine biosynthesis I in stunted groups as the children in these groups’ cell ability to make proteins and RNA necessary for cell growth could have been impaired. There is limited data on the in vivo role of Superpathway of polyamine biosynthesis I in humans. Thus, the role of the Superpathway of polyamine biosynthesis I in gut function should be explored further.

Creatinine degradation II [46] met the unadjusted p-value threshold in Wilcoxon rank-sum test but did not remain significant after Benjamini-Hochberg adjustment. In logistic regression, the pathway showed an inverse association with stunting in our cohort of young Malawian children (OR =0.78 per SD, 95% CI: 0.64-0.94), so we retained it as an exploratory observation given its potential link to stunting. Creatinine degradation II describes the biological process in which creatinine, a waste product generated from the breakdown of creatine phosphate in muscles, is metabolized and eliminated from the body. Creatinine is primarily excreted through the kidneys, and its levels in the blood are indicative of kidney function. Efficient creatinine metabolism[47,48] and renal function[49,50] are essential for maintaining overall health and facilitating growth. Recent studies suggest that low levels of creatine may suggest muscle wasting[47–49,51,52], which can occur due to various factors such as prolonged inactivity[2] and malnutrition[2,53], a prevalent occurrence among this demographic. Research shows that the link between creatinine degradation II and growth primarily lies in its association with muscle metabolism[47,49,51]. Creatine, the precursor of creatinine, plays a crucial role in energy metabolism within muscle cells[46,52]. As individuals progress through childhood, there’s a natural augmentation in muscle mass, resulting in elevated rates of creatinine production and degradation. However, this phenomenon is not viable in stunted young children. Stunting has also been linked to a metabolic disorder called Guanidinoacetate Methyltransferase (GAMT)[54] a condition that affects the body’s ability to produce creatine, which is crucial for energy storage and utilization in cells, particularly in the brain and muscles. Young children with GAMT deficiency often have reduced levels of creatine in their brain and urine, and they may exhibit symptoms such as developmental delays, intellectual disabilities and seizures[54]. However, because creatinine degradation II did not remain significant after multiple testing adjustment, these biological links remain preliminary and warrant further investigation.

Our study is one of the few studies that has explored the role of the gut microbiome in stunted growth. It utilized a large sample size, enabling a comprehensive exploration of the relationship between gut microbiota characteristics and stunted growth outcomes with increased statistical power. Through focused analysis, we identified metabolic pathways inversely associated with stunting, shedding light on potential mechanisms underlying stunting. Our study employed ASVs for gut microbiota analysis, offering higher taxonomic resolution compared to traditional Operational Taxonomic Units (OTUs). This enabled us to differentiate bacterial populations at the species level, providing a more granular understanding of the gut microbiome composition and function.

## Study limitations

While our study provides valuable insights, several limitations warrant consideration. Firstly, although 16S rRNA sequencing effectively identifies bacterial taxa, it lacks the comprehensive genomic resolution and direct functional profiling offered by shotgun metagenomics, relying instead on predictive tools such as PICRUSt2. Secondly, our secondary data analysis utilised a dataset originally collected for a trial with distinct primary objectives, which may limit the specificity and applicability of our findings.

Because the analysis was restricted to available metadata, it could not account for environmental exposures absent from the metadata, such as antibiotic use, post SQ-LNS supplementation diet, hygiene, breastfeeding history, introduction of solid foods, birth mode preterm or full-term birth, vaccination status, sibling presence, parental health and microbiota, which can significantly impact the results. For instance, antibiotic use and diet can alter the gut microbiota composition, while birth mode and breastfeeding history can influence initial microbial colonization. In addition, excluding households with a household assets Z-score >0.4 restricted the analysis to households with lower and moderate asset levels, which may limit generalizability to relatively wealthier households in this setting. Incorporating granular data on these host and environmental factors alongside prospective shotgun metagenomics will be essential to untangle their specific contributions to young children stunting.

## Conclusion

In this secondary analysis of 16S rRNA sequence data from young Malawian children, predicted gut microbial metabolic pathways were associated with stunting status. Our findings suggest an inverse association between stunting and predicted superpathway of polyamine biosynthesis I, alongside a nominal creatinine degradation II signal warranting further investigation. These results point to potential links between gut microbial metabolic activity, polyamine and muscle energy metabolism, and early childhood linear growth. Because functional profiles were inferred from 16S rRNA gene sequences in an observational secondary analysis, causal relationships and direct host and microbe mechanisms cannot be established from these data alone. Future prospective studies combining shotgun metagenomics, metabolomics, and broader clinical, dietary, and environmental metadata are needed to validate these pathways and clarify their relevance to stunting in young children.

## Acknowledgements

We thank the participant and families of the original study in Malawi, as well as field workers, clinic staff, laboratory personnel, and data management teams whose efforts made sample collection, sequencing, and data generation possible. We also acknowledge the broader iLiNS - DYAD study team and investigators for generating the primary dataset used in this secondary analysis, and Kamuzu University of Health Sciences (KuHes) for academic training.

## Author Contributions

**Conceptualization**: Peter Mangani, David Chaima, Ulla Ashorn, Jaden Bendabenda.

**Formal analysis**: Peter Mangani.

**Methodology**: Peter Mangani, Benjamin Kumwenda.

**Resources**: Ken Maleta.

**Supervision**: David Chaima, Benjamin Kumwenda.

**Validation**: Benjamin Kumwenda.

**Writing-original draft**: Peter Mangani.

**Writing-review & editing**: Peter Mangani, David Chaima, Benjamin Kumwenda, Ulla Ashorn, Yue Mei Fan, Jaden Bendabenda, Ken Maleta.

---

**S1 Table:** Confusion matrix of the random forest model evaluated on the 16S rRNA test dataset.

| **RF Prediction** | **Non stunted** | **Stunted** |
|---|---|---|
| Non stunted | <sup>a</sup>22 | <sup>b</sup>31 |
| Stunted | <sup>c</sup>11 | <sup>d</sup>41 |

**Interpretation:**
<sup>a</sup>22 samples out of 105 samples were correctly predicted as non-stunted by the Random Forest model.
<sup>b</sup>31 samples out of 105 test datasets were incorrectly classified as stunted by the Random Forest model.
<sup>c</sup>11 samples out of 105 test datasets were incorrectly classified as non-stunted by the Random Forest model.
<sup>d</sup>41 samples out of 105 test datasets were correctly predicted as stunted by the Random Forest model.

**S1 Fig:**
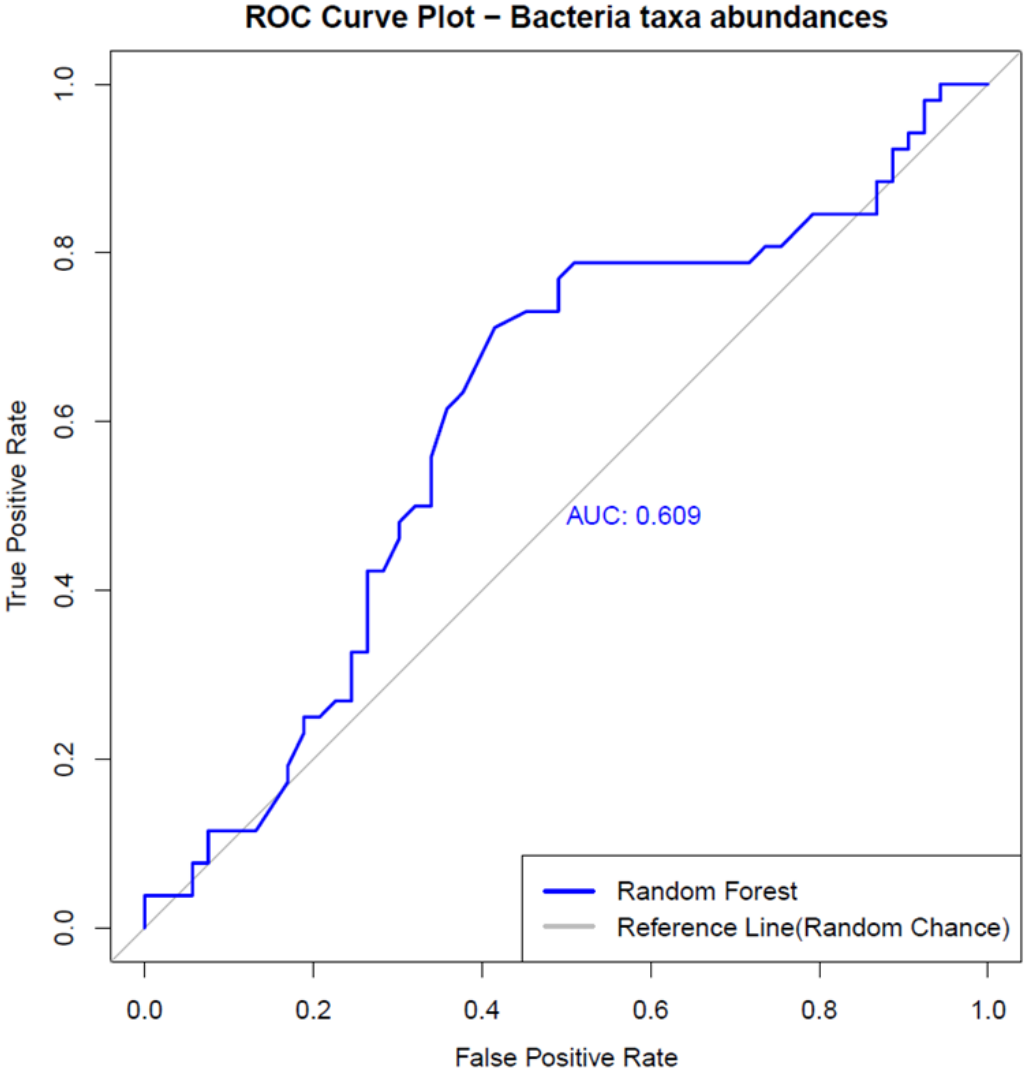
AUC – ROC curve for taxa abundancies. ROC Curve plot of True Positive Rate (TPR) against False Positive Rate (FPR) of the Random Forest Model for predicting taxa abundances between stunted and non-stunted groups. The AUC of the ROC was 0.61 suggesting the model was good in classifying bacteria taxa between the stunted and non-stunted groups. The blue line indicates the prediction done by the random forest where as the grey line indicates how the random forest would have worked if the prediction was purely based on chance.

**S2 Table:** Feature importance score from a random forest model predicting stunting from bacterial taxa abundance. Feature importance score of a FR model of bacterial taxa abundance filtered at p value < 0.05

| **Taxa** | **Overall** | **P Value** | **Adjusted P Value** |
|---|---|---|---|
| *Gemmiger_A_73129* | 89.1413032 | 0.03390 | 0.30982 |
| *Copromonas* | 82.7327091 | 0.00944 | 0.16347 |
| *Veillonella_A* | 81.1174557 | 0.03642 | 0.31340 |
| *Parabacteroides_B_862066* | 79.4532960 | 0.00172 | 0.11333 |
| *Onthenecus* | 79.0655994 | 0.00469 | 0.15044 |
| *Ruminococcus_E* | 74.3163649 | 0.00573 | 0.15044 |
| *Eubacterium_R* | 72.6839143 | 0.03135 | 0.30416 |
| *Phocaeicola_A_858004* | 71.8344038 | 0.00705 | 0.15920 |
| *Butyribacter* | 68.7149930 | 0.03647 | 0.31340 |
| *Alistipes_A_871400* | 62.5059881 | 0.00244 | 0.13043 |
| *Senegalimassilia* | 61.9681461 | 0.00392 | 0.14607 |
| *Merdisoma* | 61.3288305 | 0.04345 | 0.31768 |
| *Sutterella* | 59.1868678 | 0.04322 | 0.31768 |
| *CAG-41* | 54.6359950 | 0.01386 | 0.20734 |
| *Coprococcus_A_121497* | 54.4230913 | 0.04577 | 0.32609 |
| *Granulicatella* | 44.8586055 | 0.03715 | 0.31340 |
| *Weissella_A_338544* | 43.6567253 | 0.03143 | 0.30416 |
| *Campylobacter_D* | 38.2232317 | 0.02367 | 0.25958 |
| *C-53* | 36.8360554 | 0.00400 | 0.14607 |
| *Anaerovibrio* | 35.2006373 | 0.03947 | 0.31768 |
| *CAG-603* | 30.1693471 | 0.00278 | 0.13043 |
| *Ruminococcus_C_59129* | 25.7278665 | 0.01705 | 0.23373 |
| *VUNA01* | 23.6845761 | 0.02330 | 0.25958 |
| *Aeromonas* | 23.2423469 | 0.04269 | 0.31768 |
| *Cetobacterium_A* | 20.9849946 | 0.00871 | 0.15920 |
| *Megamonas* | 19.1874342 | 0.00850 | 0.15920 |
| *QALR01* | 16.6881869 | 0.04340 | 0.31768 |
| *Lactococcus_A_346120* | 14.4041640 | 0.00822 | 0.15920 |
| *Phocea* | 14.1705162 | 0.00594 | 0.15044 |
| *51-20* | 13.4774044 | 0.03287 | 0.30898 |
| *Barnesiella* | 13.1963979 | 0.01262 | 0.19773 |
| *Campylobacter_A* | 11.8531604 | 0.00511 | 0.15044 |
| *Pseudobutyricicoccus* | 9.7531159 | 0.04696 | 0.32609 |
| *Brachyspira* | 9.0547774 | 0.00161 | 0.11333 |
| *Ructibacterium* | 8.1348182 | 0.00014 | 0.04483 |
| *UBA6857* | 6.8458479 | 0.01222 | 0.19773 |
| *Clostridium_AQ* | 5.8850242 | 0.02906 | 0.29876 |
| *SFEB01* | 5.7570396 | 0.01880 | 0.24735 |
| *Victivallis* | 4.5087503 | 0.00855 | 0.15920 |
| *RUG705* | 4.4926632 | 0.02544 | 0.26996 |
| *Enterousia* | 4.4457258 | 0.00121 | 0.11333 |
| *MARSEILLE-P3954* | 4.3054157 | 0.01590 | 0.22744 |
| *Corynebacterium* | 3.5202021 | 0.02054 | 0.25958 |
| *CAG-417* | 2.0081649 | 0.04211 | 0.31768 |
| *Succinatimonas* | 1.5796141 | 0.00030 | 0.04971 |
| *DTU089* | 0.8878786 | 0.02141 | 0.25958 |
| *Negativibacillus* | 0.6900665 | 0.04758 | 0.32609 |
| *Pediococcus* | 0.3424594 | 0.02237 | 0.25958 |

RF = Random Forest
The p values were derived after performing Wilcoxon rank -sum test

**S2 Fig:**
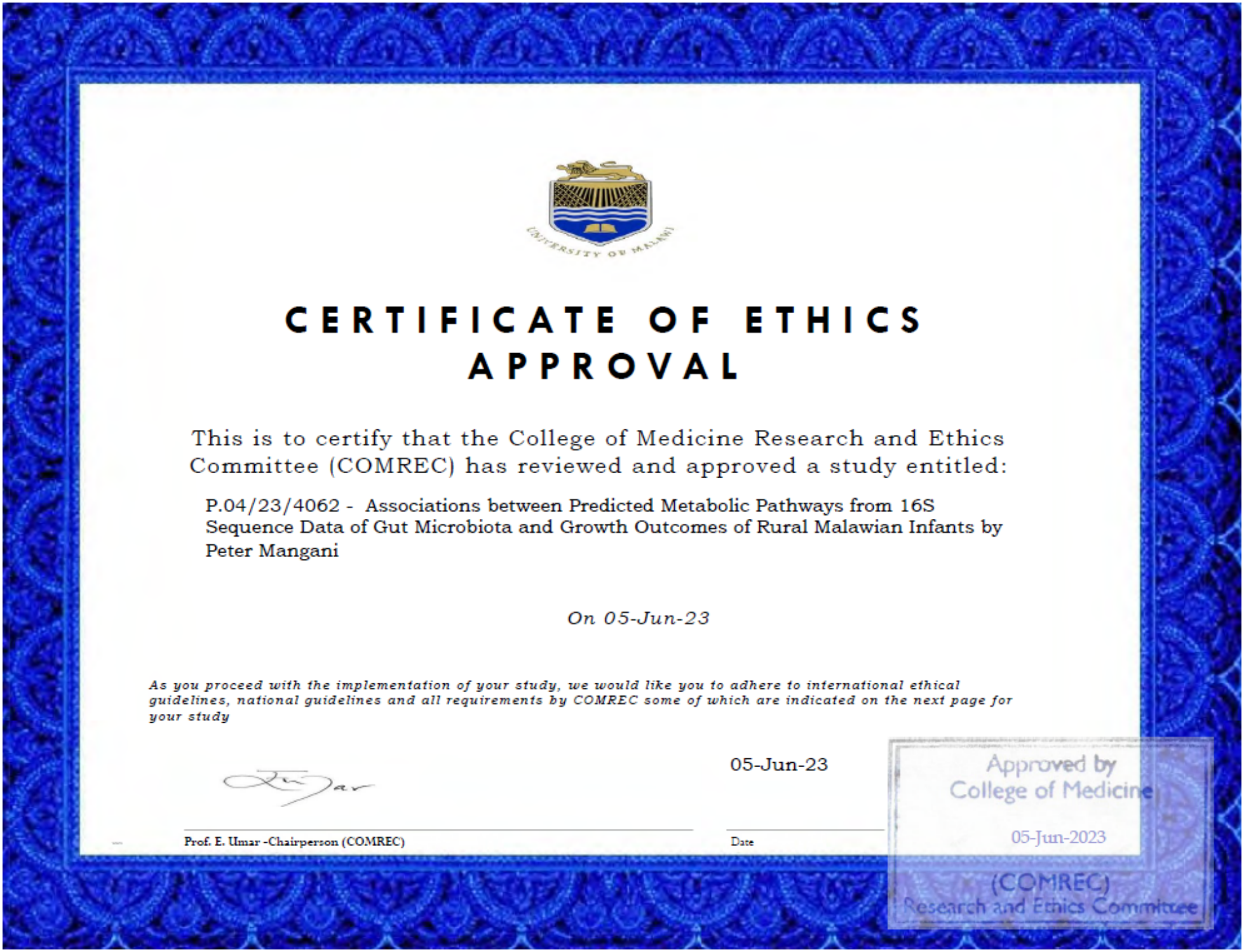
Certificate of ethical approval.

